# MalusSage 1.0: a large language model for evidence-grounded apple research

**DOI:** 10.64898/2026.12.11.772858

**Authors:** Zeyuan Liu, Xiaojuan Wang, Chaochao Li, Xuejing Cao, Xiangnian Su, Yibo Bai, Meng Li, Weixiao Zhang, Jieqiang He, Xinbao Dai, Enhui Qian, Xiang Zhou, Jiahui Wen, Chundong Niu, Xuewei Li, Yongfeng Zhou, Qingmei Guan, Yinpeng Xie

## Abstract

Advances in apple (*Malus domestica*) biology increasingly depend on the integration of scientific literature and heterogeneous multi-omics data, yet the application of large language models (LLMs) in apple research remains limited by insufficient domain-specific knowledge and access to experimental evidence. In this study, we developed MalusSage 1.0, an evidence-grounded LLM based on a 27-billion-parameter backbone through continual pre-training on 556,410 domain documents and supervised fine-tuning on 250,000 instruction-response pairs. A dual-track retrieval-augmented generation (RAG) framework integrates 552,857 literature passages from 37,608 scientific publications and textbooks with over 1.47 million structured multi-omics records. Domain adaptation reduced domain perplexity by 21.2%, while retrieval augmentation increased factual extraction accuracy by 29.4-47.7 percentage points and the proportion of evidence-supported answer content from 69.33% to 86.93%. In research-direction synthesis, retrieval augmentation improved evidence coverage, logical synthesis, research utility, and completeness, increasing the mean expert-rated review-quality score from 2.10 to 2.70 on a 0-3 scale. MalusSage 1.0 was implemented as an interactive web platform (https://www.malussage.cn/) integrating evidence-grounded question answering, research synthesis, multi-omics exploration, and data visualization. Our study highlights the value of combining domain-specific language modeling with traceable biological evidence and establishes an integrated framework to support functional genomics, candidate-gene prioritization, and hypothesis generation for biological research and molecular breeding in apple.

## Introduction

Apple (*Malus domestica* Borkh.) is one of the most economically important fruit crops worldwide, and its genetic improvement is central to breeding for fruit quality, environmental adaptation, and sustainable production. Advances in apple genomics and functional biology have substantially improved our understanding of the molecular mechanisms underlying agronomic traits. The high-quality apple genomes established a basis for systematic studies of genome organization, gene evolution, and fruit development (Velasco et al., 2010; Daccord et al., 2017), and subsequent advances in haplotype-resolved telomere to telomere reference genome assembly and annotation have further supported functional genomics and molecular breeding (Su et al., 2024). In parallel, high-throughput sequencing and multi-omics technologies have enabled systematic analyses of gene expression, transcriptional regulation, chromatin accessibility, and metabolic variation (Sun et al., 2020; Cao et al., 2025; Li et al., 2025). Integrative analyses of genomic and metabolomic variation have shown how combined molecular datasets can be used to identify candidate genes and investigate the genetic basis of complex agronomic traits in apple (Bilbrey et al., 2021; Lin et al., 2023). More broadly, integrating multiple molecular layers provides a system-level view of biological processes that cannot be fully resolved from individual omics datasets (Subramanian et al., 2020). The scientific value of these resources, however, depends on the ability to connect findings across publications, experimental conditions, and data types. As the volume and complexity of apple-related information increase, the retrieval of relevant knowledge, evaluation of supporting evidence, and translation of accumulated findings into testable hypotheses become increasingly demanding.

Large language models (LLMs) offer one means of addressing this requirement through scientific knowledge extraction, question answering, and research synthesis (B. Li et al., 2026; C. Li et al., 2026; S. Wang et al., 2025; Z. Wang et al., 2025; W. Zhang et al., 2026; Y. Zhang et al., 2026). Their capacity to process natural language and synthesize information from diverse sources may make complex scientific knowledge more accessible. Direct application of general-purpose LLMs to specialized biological research nevertheless remains limited. Scientific LLMs can generate plausible but incorrect statements or references, commonly described as hallucinations, which undermine the reliability and reproducibility of scientific interpretation (Farquhar et al., 2024; Q. Zhang et al., 2025). Plant science also encompasses extensive technical terminology, gene identifiers, abbreviations, and context-dependent biological relationships that may be poorly represented in general-purpose training corpora. Because the same abbreviation or gene symbol can have different meanings across biological contexts, accurate interpretation often depends on specialized domain knowledge (Yu et al., 2026). This issue is particularly relevant to apple research, in which molecular mechanisms frequently need to be interpreted across cultivars, tissues, developmental stages, and experimental treatments. Recent plant-oriented systems, including PlantGPT for *Arabidopsis* functional genomics and SeedLLM·Rice for rice biology, have established the feasibility of specialized language-model applications for crop and plant research (R. Zhang et al., 2025; Yang et al., 2025). An apple-focused system that connects domain-specific language understanding with heterogeneous apple multi-omics resources, however, remains to be developed.

Domain adaptation provides a foundation for improving LLM performance in specialized scientific fields. Continual pre-training on domain-specific corpora allows models to acquire specialized terminology, knowledge distributions, and language patterns that are underrepresented in general-purpose training data (Gururangan et al., 2020). Subsequent supervised fine-tuning further aligns model behavior with domain-specific instructions and research tasks. Crop-oriented language-model studies support this strategy. SeedLLM·Rice combined crop-specific continual pre-training, supervised fine-tuning, and expert-centered evaluation to improve performance in rice biology (Yang et al., 2025), whereas PlantGPT integrated plant functional genomics knowledge with language-model fine-tuning and literature retrieval to support gene-phenotype questions (R. Zhang et al., 2025). PlantScience.ai subsequently combined plant-specific knowledge graphs with citation-aware retrieval and natural-language generation to support evidence-based scientific interactions (Yu et al., 2026). Domain adaptation alone, however, cannot ensure accurate recovery of experiment-specific measurements, molecular associations, or the contextual details of individual studies. Biological knowledge is continually updated, and quantitative observations are often conditional on specific experimental settings. Conventional language-model benchmarks also do not necessarily assess the interpretation of experimental results, integration of multi-omics evidence, or traceability of scientific claims. Domain-specific evaluation frameworks must therefore assess both scientific knowledge and the ability to interpret and retrieve its supporting evidence.

Retrieval-augmented generation (RAG) complements domain adaptation by connecting language models to external knowledge sources during response generation. Rather than depending exclusively on information encoded in model parameters, RAG retrieves relevant evidence for incorporation into the generation process, thereby providing access to updated information and enabling source-level verification (Faridi et al., 2026). Knowledge graphs offer an additional means of representing biological entities and their relationships explicitly, which facilitates the integration of heterogeneous information and the retrieval of connected biological concepts (Pan et al., 2024). Recent graph-based RAG methods have also combined semantic retrieval with structured relationships to improve the contextual relevance of generated responses (Peng et al., 2024). In plant science, PlantConnectome used large-scale literature mining to construct a knowledge graph linking genes, gene products, metabolites, and other biological entities across thousands of publications (Lim et al., 2025). Literature-based knowledge and structured multi-omics measurements nevertheless serve distinct, complementary functions. Scientific publications preserve experimental context, biological interpretations, and mechanistic explanations, whereas structured datasets permit the retrieval and comparison of specific quantitative observations. Integrating these evidence types within a common retrieval framework may therefore provide a more complete basis for scientific question answering and research synthesis than either source alone. Retrieved evidence, however, does not by itself guarantee correct interpretation. Evidence relevance, experimental context, and the correspondence between retrieved records and generated claims must remain available for verification.

To address these requirements, we developed MalusSage 1.0, an evidence-grounded language-model framework for apple research that combines domain adaptation with literature and structured-data retrieval. MalusSage is based on a 27-billion-parameter language-model backbone and combines continual pre-training on apple-related scientific resources with supervised fine-tuning using 250,000 domain-specific instruction-response pairs. We also constructed two complementary evidence resources: a curated scientific literature collection and a harmonized set of genomic, transcriptomic, chromatin, and metabolomic records. A dual-track retrieval framework enables the model to retrieve relevant publications and structured biological measurements while retaining links to the original sources. To evaluate the contributions of domain adaptation and retrieval augmentation, we established an apple-specific framework covering language modeling, professional question answering, evidence-based information extraction, and long-form synthesis of research directions. The domain-adapted model and dual-track retrieval architecture were then incorporated into an interactive web platform that connects evidence-grounded question answering and research synthesis with gene-centric multi-omics exploration and data visualization. By linking specialized language understanding to traceable biological evidence and analytical functions, MalusSage 1.0 provides an integrated resource for functional genomics, candidate-gene prioritization, hypothesis generation, and molecular breeding in apple.

## Results

### Overview of the MalusSage system

MalusSage 1.0 was developed to integrate apple-specific biological knowledge with domain-adapted language modeling, providing a unified foundation for research-oriented applications. To establish this foundation, we assembled genomic, transcriptomic, regulatory, metabolomic, and literature resources under a harmonized framework based on the GDT2T reference genome (Figure 1A). The collection encompassed 363 RNA-seq samples, 79 chromatin profiling datasets, 498 metabolomic records, and 37,608 scientific publications and textbooks (Supplementary Figure 1A, D; Supplementary Tables 1-4). By standardizing 44,375 reference gene identifiers and harmonizing experimental records, we established two complementary resource layers: domain-specific training corpora and curated evidence repositories. The training corpora comprised 556,410 continual pre-training (CPT) documents and 250,000 supervised fine-tuning (SFT) question-answer pairs (Supplementary Figure 3A, B; Supplementary Tables 6 and 7). The evidence repositories contained 552,857 literature passages together with the structured multi-omics records described below.

**Figure 1.**
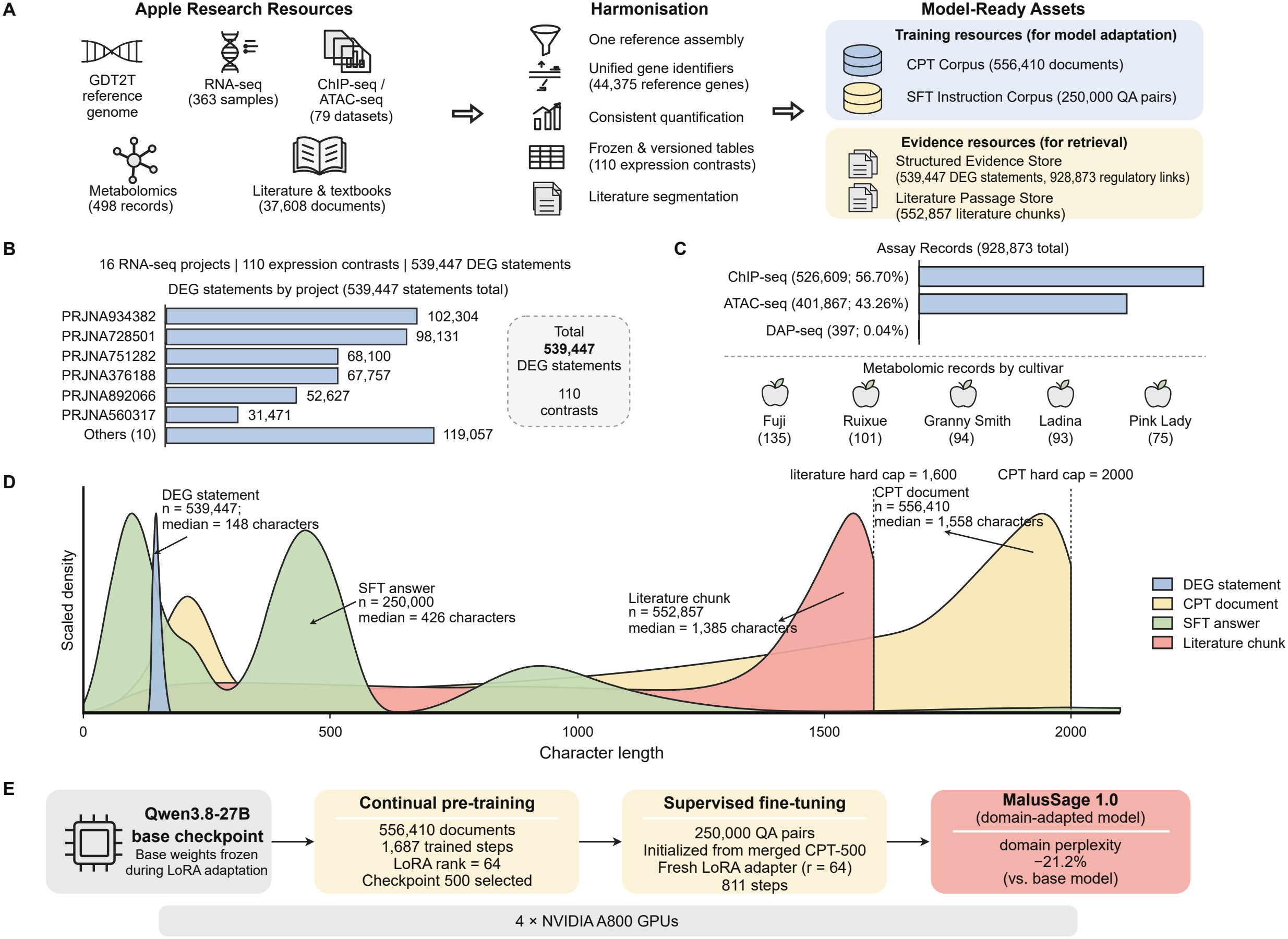
Assembly of apple-specific research resources and domain-adaptive training of MalusSage 1.0. (A) Collection and harmonization of apple research resources using the GDT2T reference genome and unified gene identifiers, followed by the construction of training corpora and evidence repositories. (B) Distribution of 539,447 differentially expressed gene (DEG) statements across 16 RNA-seq projects comprising 110 experimental contrasts. The six largest projects are shown separately, with the remaining ten grouped as Others. (C) Composition of 928,873 regulatory records from ChIP-seq, ATAC-seq, and DAP-seq assays (upper panel) and distribution of 498 metabolomic measurement records across five apple cultivars (lower panel). (D) Character-length distributions of DEG statements, continual pre-training (CPT) documents, supervised fine-tuning (SFT) answers, and literature chunks. Median lengths and length limits are indicated. Density curves were scaled for visual comparison, and SFT answers exceeding 2,000 characters (2.64%) were retained in the dataset but omitted from the plot. (E) Sequential domain adaptation of the Qwen3.8-27B base model through LoRA-based CPT on 556,410 documents and SFT on 250,000 instruction-response pairs. The CPT-500 adapter was merged into the backbone before SFT with a newly initialized LoRA adapter. Both training stages used four NVIDIA A800 GPUs. Domain perplexity decreased by 21.2% relative to the base model.

Transcriptomic analyses across 110 experimental contrasts from 16 RNA-seq projects yielded 539,447 differentially expressed gene (DEG) statements (Figure 1B; Supplementary Figure 1A-C; Supplementary Tables 2 and 5). The gene-length normalization convention used in expression analysis was additionally evaluated to ensure consistency across alternative gene-length estimates (Supplementary Figure 2). Complementary regulatory evidence comprised 928,873 records from ChIP-seq, ATAC-seq, and DAP-seq assays, with ChIP-seq and ATAC-seq contributing 56.70% and 43.26%, respectively (Figure 1C; Supplementary Table 3). The metabolomic resource comprised 498 measurement records across five cultivars, covering volatile compounds, polyphenols, and lipids (Figure 1C; Supplementary Table 4). Together, these resources capture gene expression, regulatory observations, and metabolic variation across diverse experimental contexts, establishing a structured basis for subsequent evidence retrieval and biological interpretation.

The assembled resources differed markedly in their textual representations (Figure 1D). DEG statements provided compact descriptions of experimental observations (median, 148 characters), whereas CPT documents and literature chunks preserved more extensive scientific context (medians, 1,558 and 1,385 characters, respectively). SFT answers showed a median length of 426 characters, reflecting the distinct format of instruction-based responses. The thematic distributions of the CPT and SFT corpora further illustrated their complementary coverage of apple-related research domains (Supplementary Figure 3A, B; Supplementary Tables 6 and 7).

Building on these resources, we developed MalusSage 1.0 through sequential CPT and SFT of the Qwen3.8-27B foundation model (Figure 1E). CPT incorporated 556,410 domain-specific documents, followed by SFT using 250,000 instruction-response pairs initialized from the merged CPT checkpoint (Supplementary Table 8; Supplementary Figure 3C, D). The resulting model achieved a 21.2% reduction in domain perplexity relative to the base model, indicating improved language modeling of apple-specific scientific content.

### Domain adaptation and evaluation of MalusSage 1.0

We evaluated the effects of domain adaptation by comparing the Base, CPT-500, and SFT-811 checkpoints within a four-tier framework and through blinded expert assessment (Figure 2A). All three checkpoints were tested on the same held-out datasets using identical decoding settings. Comparisons between successive checkpoints allowed us to assess the contributions of continual pre-training and supervised fine-tuning separately. Domain perplexity decreased from 6.4141 for Base to 5.0255 for CPT-500 and remained at 5.0530 after SFT (Figure 2B). Thus, the improvement in domain language modeling obtained during continual pre-training was largely retained after instruction tuning.

**Figure 2.**
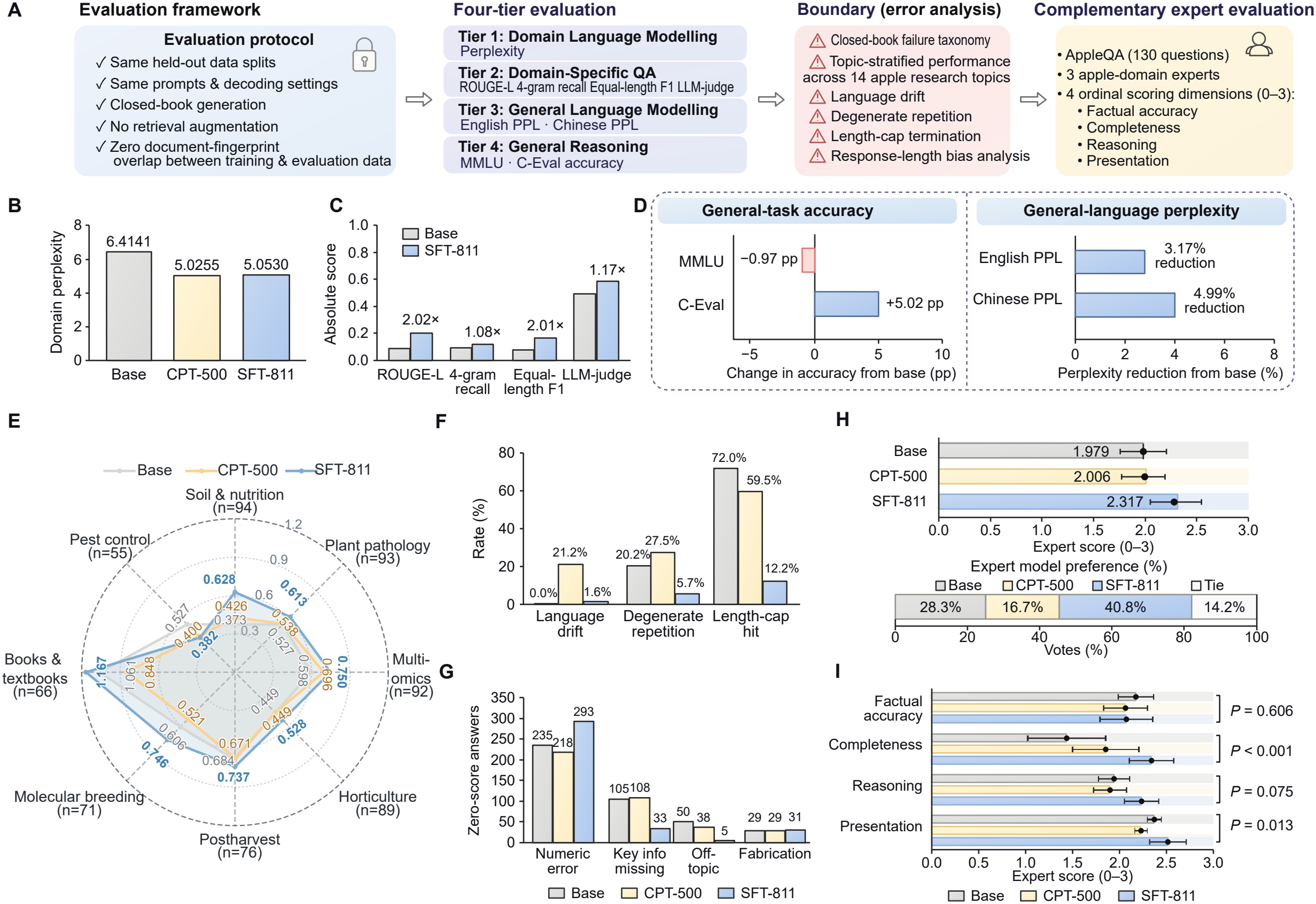
Evaluation of apple-specific language modeling, question answering, and expert-rated performance during domain adaptation. (A) Evaluation framework for Base, CPT-500, and SFT-811, comprising four tiers of automated evaluation, generation-boundary analysis, and complementary expert assessment. All checkpoints were evaluated under identical closed-book conditions without retrieval augmentation. (B) Domain perplexity of the three checkpoints on the held-out domain validation set. (C) Domain-specific question-answering performance of Base and SFT-811 measured by ROUGE-L, 4-gram recall, equal-length F1, and LLM-judge score. Values above the bars indicate score ratios relative to Base. (D) Changes in MMLU and C-Eval accuracy (left, percentage points) and relative reductions in English and Chinese perplexity (right, percentages) from Base to SFT-811. (E) Topic-level LLM-judge scores across eight categories comprising 636 questions from the 14-category automated evaluation. Question numbers are indicated in parentheses. (F) Proportions of responses exhibiting language drift, degenerate repetition, or termination at the generation-length cap. (G) Counts of zero-scored responses across four representative error categories. The complete error distribution for SFT-811 is provided in Supplementary Figure 3E. (H) Overall expert scores (upper) and model preference distributions (lower) for 130 AppleQA questions independently evaluated by three apple-domain experts. Overall scores were calculated as the equally weighted mean of four dimensions rated on a 0-3 scale. (I) Expert scores for factual accuracy, completeness, reasoning, and presentation. Error bars in (H) and (I) represent question-level bootstrap 95% confidence intervals. *P* values were obtained using two-sided paired Wilcoxon signed-rank tests comparing SFT-811 with Base at the question level.

SFT produced larger gains in answer formulation than in lexical content coverage (Figure 2C). Relative to Base, SFT-811 achieved 2.02-fold and 2.01-fold increases in ROUGE-L and equal-length F1 scores, respectively. The corresponding ratios for the LLM-judge score and 4-gram recall were 1.17 and 1.08. These results suggest that SFT primarily improved answer formulation rather than the amount of reference content reproduced. General capabilities were largely preserved after domain adaptation (Figure 2D). C-Eval accuracy increased by 5.02 percentage points, whereas MMLU accuracy decreased by 0.97 percentage points. General-language perplexity also decreased by 3.17% for English and 4.99% for Chinese.

To examine topic-level performance, we compared LLM-judge scores across eight categories comprising 636 questions from the broader 14-category automated evaluation (Figure 2E). SFT-811 achieved higher scores than Base in seven of the eight categories, with the largest increases observed in soil and nutrition (+0.26), multi-omics (+0.15), and molecular breeding (+0.14). SFT also reduced several generation failures that were frequent after CPT (Figure 2F). Language drift decreased from 21.2% to 1.6%, degenerate repetition from 27.5% to 5.7%, and termination at the generation-length cap from 59.5% to 12.2%. Consistent with these changes, error analysis showed fewer responses with missing key information or off-topic content (Figure 2G). Numerical inaccuracies, however, remained a major source of residual error. Among the 394 zero-scored SFT-811 responses, numerical or parameter errors accounted for 74.4% (293/394), representing the predominant error category (Figure 2G and Supplementary Figure 3E).

Blinded expert assessment provided an independent evaluation of model performance. Three apple-domain experts scored responses to 130 questions on four ordinal dimensions (Figure 2H, I; Supplementary Table 9). The mean overall score was 1.979 for Base, 2.006 for CPT-500, and 2.317 for SFT-811. SFT-811 responses accounted for the largest proportion of expert preferences (40.8%), followed by Base (28.3%) and CPT-500 (16.7%), with ties accounting for the remaining 14.2%. Compared with Base, SFT-811 achieved significantly higher scores for completeness (*P* < 0.001) and presentation (*P* = 0.013), whereas differences in factual accuracy (*P* = 0.606) and reasoning (*P* = 0.075) were not statistically significant (Figure 2I). Collectively, these results indicate that sequential domain adaptation improved apple-specific language modeling, answer formulation, generation stability, and expert-rated response quality. The remaining limitations in experiment-specific factual accuracy motivated us to incorporate external evidence through retrieval-augmented generation.

### Retrieval augmentation for evidence-grounded question answering

The preceding evaluation indicated that domain adaptation improved answer formulation but did not fully address the limitations of parametric factual recall. We therefore developed a dual-track retrieval-augmented generation framework, hereafter referred to as RAG1, that integrates literature retrieval with structured multi-omics evidence (Figure 3A). The two retrieval tracks reflect the complementary nature of knowledge in apple functional genomics: structured molecular records and contextual findings distributed across scientific publications. The structured track contains frozen relational tables with 928,873 molecular links and 539,447 statements, whereas the literature track indexes 552,857 text chunks from 37,608 scientific publications and textbooks. Retrieved records are formatted as numbered evidence blocks, with [S] identifiers assigned to structured records and [D] identifiers to literature passages. These blocks are incorporated into the model context while retaining links to the underlying records (Supplementary Figure 4A-D).

**Figure 3.**
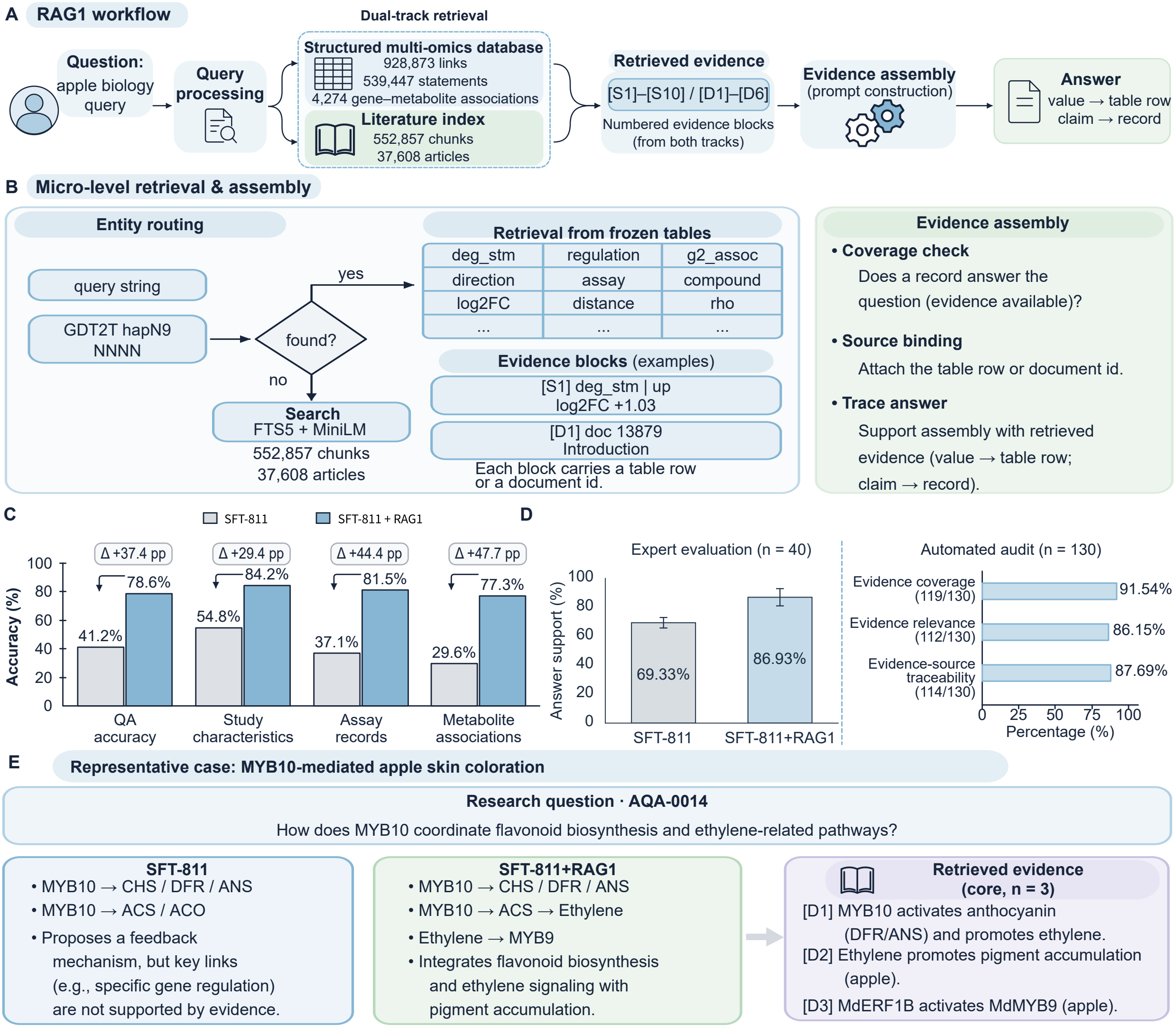
Retrieval augmentation increases factual accuracy and evidence support in apple-domain question answering. (A) Overview of the RAG1 dual-track retrieval workflow integrating structured multi-omics records and indexed literature passages. Retrieved evidence is incorporated into the generation context with structured-record [S] and literature-source [D] identifiers. (B) Simplified representation of entity routing, record retrieval, and evidence assembly. Structured records were retrieved from frozen relational tables, whereas literature passages were retrieved through the multistage pipeline. Source binding and evidence coverage were checked before generation. (C) Factual accuracy of SFT-811 and SFT-811+RAG1 across four evaluation tasks: question answering, study-characteristic extraction, assay-record extraction, and metabolite-association extraction. Labels above paired bars indicate absolute improvements in percentage points (pp). (D) Expert assessment of answer support using 40 paired questions (left) and automated audit of evidence coverage, evidence relevance, and evidence-source traceability across 130 questions (right). All three audit metrics were calculated using 130 questions as the denominator. (E) Representative comparison of SFT-811 and SFT-811+RAG1 responses to a question concerning MYB10-mediated apple skin coloration, with corresponding retrieved literature evidence.

The two retrieval tracks use different query procedures (Figure 3B). Structured queries are matched against relational tables containing differential-expression statements, regulatory relationships, and gene-metabolite associations. Literature queries are processed by a combined sparse and dense retrieval pipeline. Both tracks return the retrieved entries or passages together with their source identifiers. Representative retrieval outputs illustrate how these procedures preserve experimental values, biological annotations, and source information across different evidence types (Supplementary Figure 4A-D). During evidence assembly, these materials are organized into a context that provides the fine-tuned model with molecular values and relevant experimental descriptions. Retrieval and generation remain separate stages: the retrieval layer supplies external evidence, whereas the model selects and interprets that evidence when composing an answer. Retrieving evidence therefore does not guarantee that the interpretation drawn from it is adequately supported.

We first evaluated RAG1 on four factual question-answering and information-extraction tasks (Figure 3C). Overall QA accuracy increased from 41.2% with SFT-811 to 78.6% with SFT-811+RAG1, corresponding to a gain of 37.4 percentage points. Accuracy in study-characteristic extraction increased from 54.8% to 84.2%, and accuracy in assay-record extraction increased from 37.1% to 81.5%. Metabolite-association extraction showed the largest gain, increasing from 29.6% to 77.3%. Improvements were observed in all four task families and ranged from 29.4 to 47.7 percentage points. The larger gains in assay-record and metabolite-association extraction are consistent with the earlier observation that specific experimental records and molecular associations are difficult to recover from parametric knowledge alone.

We then assessed whether the higher factual accuracy was accompanied by stronger evidential support in the generated answers (Figure 3D). In a paired expert evaluation of 40 apple-domain questions, supported content accounted for 69.33% of the SFT-811 answers and 86.93% of the SFT-811+RAG1 answers. Under this evaluation, retrieval augmentation increased the proportion of generated content supported by the available evidence. An automated audit of 130 questions separately examined the evidence returned by the retrieval layer (Supplementary Table 9). Evidence was available for 119 questions (91.54%), relevant evidence was identified for 112 questions (86.15%), and identifiable source records were retained for 114 questions (87.69%). These metrics describe distinct aspects of retrieval performance. Coverage measures whether evidence was retrieved, relevance measures its correspondence to the question, and source traceability records whether its origin could be identified.

The question on MYB10-mediated apple skin coloration provides an example of how retrieval affected the construction of a mechanistic explanation (Figure 3E). Both SFT-811 and SFT-811+RAG1 associated MYB10 with anthocyanin biosynthesis and ethylene-related regulation. The closed-book response also proposed specific transcriptional feedback relationships for which direct evidence was limited. By contrast, the retrieval-augmented response was organized around anthocyanin biosynthetic genes, MYB10-associated ethylene production, and ethylene-pathway regulation involving MYB transcription factors. The retrieved literature supported individual components of this account, including MYB10-associated anthocyanin accumulation, transcriptional activation of ethylene-biosynthetic genes, and MdERF1B-mediated regulation of *MdMYB9*. These observations can be combined into a broader regulatory interpretation, but they do not establish every proposed connection as a direct causal interaction. This example illustrates how external evidence can support mechanistic interpretation while also defining the boundary between experimentally reported relationships and higher-order biological inference.

Across these evaluations, retrieval augmentation complemented the effects of domain-specific fine-tuning. Domain adaptation improved the formulation of apple-domain responses, whereas RAG1 increased factual accuracy and the proportion of answer content supported by retrieved evidence. Its effectiveness nevertheless depended on whether relevant records were retrieved and whether the model interpreted those records within the scope of the underlying experiments. RAG1 therefore provides a traceable evidence base for biological reasoning, while the validity of the resulting interpretation remains contingent on evidence quality and appropriate use of experimental context.

### MalusSage supports evidence-grounded synthesis of complex research directions in apple

Factual extraction can often be resolved from a single structured record, whereas research-direction synthesis requires findings from multiple studies to be connected without losing their evidential provenance. MalusSage implements this process through a retrieval-augmented workflow that decomposes a user-defined research direction into four to eight sub-questions concerning candidate genes and variants, regulatory mechanisms, research progress, and knowledge gaps (Figure 4A). Literature evidence is retrieved separately for each sub-question and incorporated into a structured review with statement-level citation identifiers. A post-generation audit can then examine evidence-ID consistency and source-statement alignment. This workflow was designed to preserve the connection between scientific statements and their supporting sources while integrating evidence across studies.

**Figure 4.**
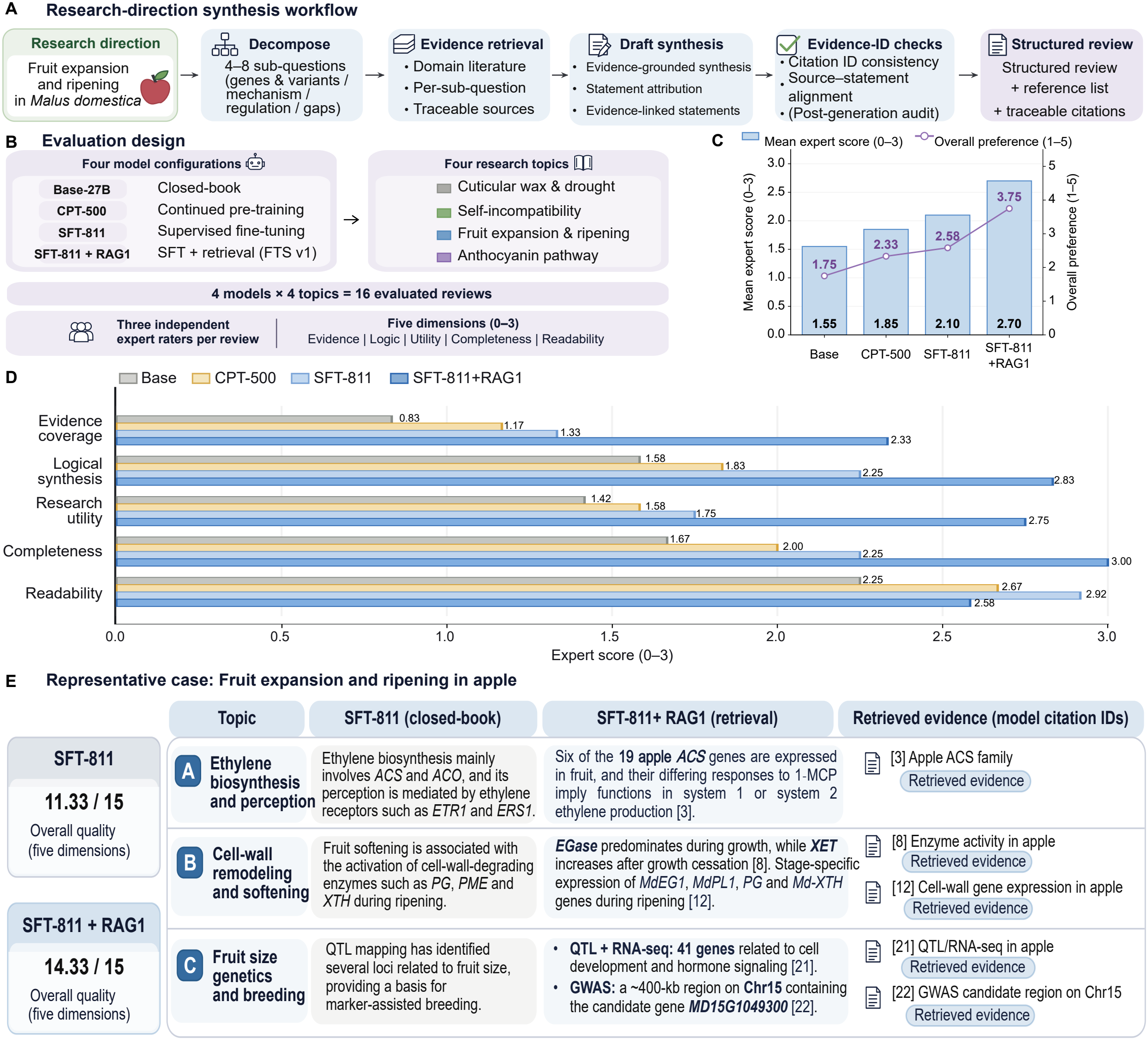
MalusSage integrates literature evidence for apple research-direction synthesis. (A) Workflow for evidence-grounded research-direction synthesis, including decomposition into 4-8 sub-questions, literature retrieval, draft synthesis, and post-generation evidence auditing to produce a structured review with traceable citations. (B) Expert evaluation of 16 reviews generated by four model configurations across four apple research topics. Each review was independently assessed by three experts on five quality dimensions (0-3) and overall preference (1-5). (C) Mean review-quality scores (bars) and overall preference scores (purple line) across the four model configurations. (D) Expert scores for evidence coverage, logical synthesis, research utility, completeness, and readability. Values in (C) and (D) are descriptive means across four research topics and three expert ratings per review. (E) Representative comparison of reviews generated by SFT-811 and SFT-811+RAG1 on fruit expansion and ripening in apple, highlighting ethylene biosynthesis and perception, cell-wall remodeling and softening, and fruit size genetics and breeding. Overall quality scores are reported on a 0-15 scale. The numbered citations correspond to retrieved literature sources, and gene identifiers are retained as reported in the original publications.

We compared four model configurations: Base-27B, CPT-500, SFT-811, and SFT-811 with retrieval augmentation (SFT-811+RAG1). The four research topics were cuticular wax and drought response, self-incompatibility, fruit expansion and ripening, and anthocyanin biosynthesis (Figure 4B). Each model generated one review for each research direction, yielding 16 reviews. Three independent experts scored every review for evidence coverage, logical synthesis, research utility, completeness, and readability on a scale from 0 to 3. Overall preference was evaluated separately on a scale from 1 to 5.

Mean review-quality and preference scores increased across the four model configurations (Figure 4C). The mean five-dimensional quality score increased from 1.55 for Base-27B to 1.85 for CPT-500, 2.10 for SFT-811, and 2.70 for SFT-811+RAG1. Mean overall preference followed the same ordering, with scores of 1.75, 2.33, 2.58, and 3.75, respectively. Compared with SFT-811, retrieval augmentation increased mean review quality by 0.60 points on the 0-3 scale and mean preference by 1.17 points on the 1-5 scale. Topic-specific and individual-expert scores are presented in Supplementary Figure 5A, B.

The largest gains occurred in evidence-related and research-oriented criteria (Figure 4D). From SFT-811 to SFT-811+RAG1, evidence coverage increased from 1.33 to 2.33, logical synthesis from 2.25 to 2.83, research utility from 1.75 to 2.75, and completeness from 2.25 to 3.00. Readability decreased from 2.92 to 2.58. Retrieval augmentation therefore improved four of the five assessed dimensions, with readability as the exception.

The review of fruit expansion and ripening provides a representative comparison (Figure 4E). The standalone SFT-811 review (V013) described ethylene biosynthesis and perception, cell-wall remodeling, and the genetic basis of fruit size mainly through general biological relationships. The retrieval-augmented review (V006) included more study-specific information on the apple ACS gene family and ethylene-production systems, changes in cell-wall enzyme activity and gene expression during ripening, and candidate genes and genomic regions associated with fruit development. In the selected examples, citation identifiers linked these statements to retrieved literature evidence. The SFT-811 review contained no explicit literature citations. The mean expert scores for the two representative reviews were 11.33/15 for SFT-811 and 14.33/15 for SFT-811+RAG1.

Citation identifiers locate the retrieved supporting materials and enable traceability. The evidence audit identified citation and attribution problems outside the selected examples, including metadata inconsistencies in reference records and incomplete support for some assessed statements (Supplementary Figure 5C, D). Specifically, 11 of 14 reference records (78.6%) passed metadata verification, while 43 of 47 assessed statements (91.5%) were directly supported by their associated references. Overall, the expert assessment and representative comparison indicate that retrieval augmentation enriched apple-specific scientific reviews with study-specific evidence and improved evidence coverage, logical synthesis, research utility, and completeness, although readability decreased modestly.

### A web platform for evidence-grounded synthesis and multi-omics exploration

Building on the domain-adapted model and complementary evidence resources, we developed MalusSage as an interactive web platform (https://www.malussage.cn/) that integrates evidence-grounded question answering, research-direction synthesis, and scientific visualization (Figure 5A). The platform links literature-derived knowledge to structured molecular records and analytical tools, enabling researchers to progress from textual information retrieval to hypothesis formulation and data exploration.

**Figure 5.**
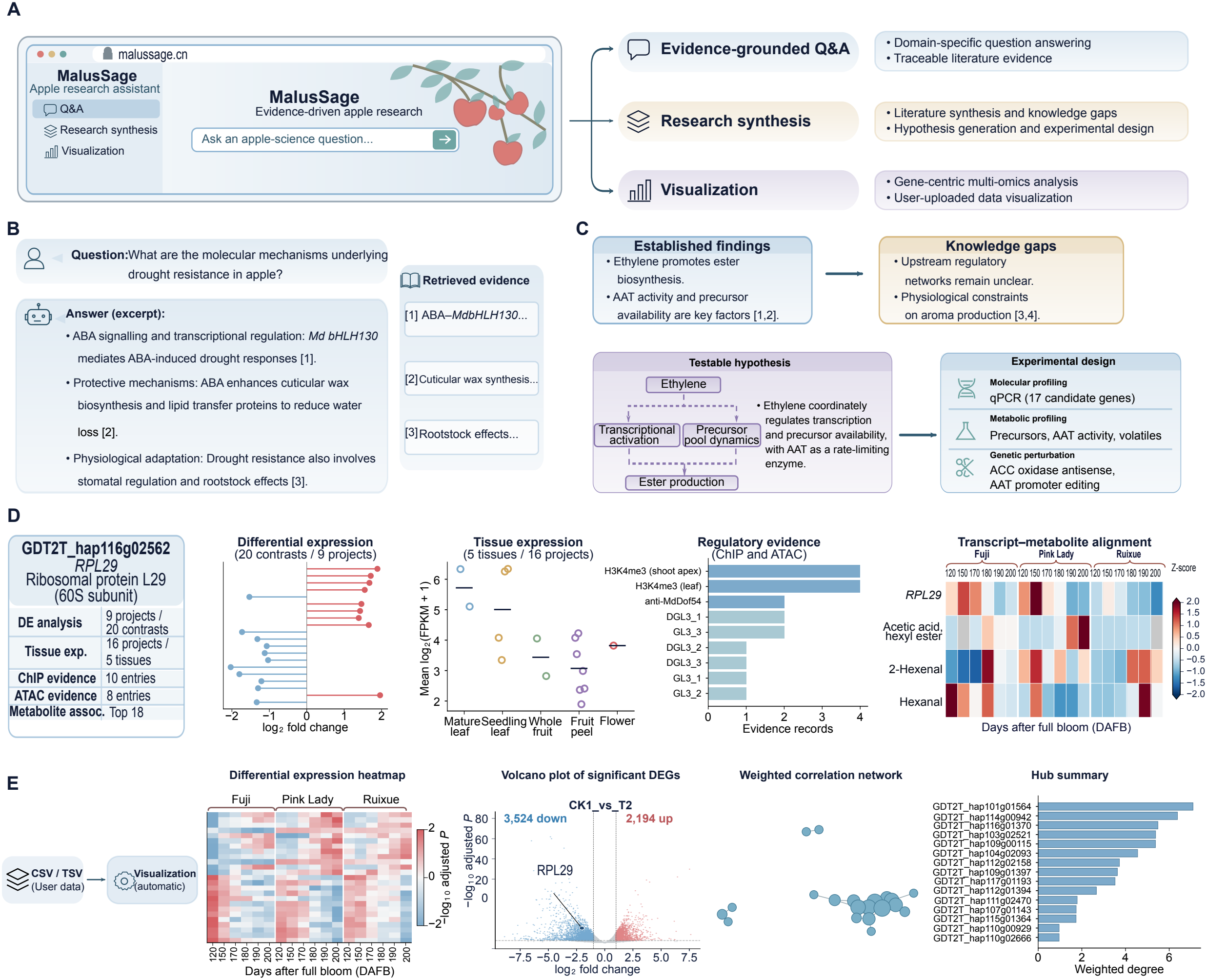
Web-based implementation of MalusSage for apple research. (A) Overview of the MalusSage web platform, integrating evidence-grounded question answering, research-direction synthesis, and multi-omics visualization. (B) Representative answer to a question concerning the molecular mechanisms of drought resistance in apple, with retrieved literature linked through citation identifiers. (C) Representative research-direction synthesis on apple fruit ripening and aroma formation, including established findings, knowledge gaps, a testable hypothesis, and proposed experimental strategies. Dashed lines indicate hypothetical biological relationships. (D) Gene-centric multi-omics exploration of RPL29 (GDT2T_hap116g02562), showing differential-expression records from 20 contrasts across nine projects, expression profiles across five tissues from 16 projects, ChIP-seq and ATAC-seq regulatory evidence, and transcript-metabolite associations across three cultivars and six developmental stages. Heatmap values represent row-standardized profiles. (E) Visualization of user-uploaded apple datasets, including a differential-expression heatmap of 25 genes across 18 conditions, a volcano plot showing 5,718 significant differentially expressed genes (3,524 downregulated and 2,194 upregulated), a weighted correlation network of 20 nodes and 33 edges, and the top 15 nodes ranked by weighted degree. Edge weights represent absolute Pearson correlation coefficients calculated from log_2_ fold-change profiles across 17 non-reference conditions. The network represents exploratory expression associations rather than experimentally validated regulatory relationships.

To illustrate evidence-grounded question answering, we investigated the molecular mechanisms underlying drought resistance in apple (Figure 5B). MalusSage grouped the retrieved evidence into related biological processes involving abscisic acid (ABA) signaling and transcriptional regulation, cuticular wax biosynthesis, and physiological adaptation. Inline citations linked individual biological statements in the generated response to their source literature, enabling users to examine the supporting evidence. Mechanistic explanations therefore remained connected to the experimental contexts from which they were derived.

MalusSage also structured existing knowledge in terms of research gaps, testable hypotheses, and potential experimental strategies. In a representative case concerning fruit ripening and aroma formation, the system summarized ethylene-dependent ester biosynthesis and the contributions of alcohol acyltransferase (AAT) activity and precursor availability. It also identified unresolved upstream regulatory mechanisms and physiological constraints on aroma production (Figure 5C). The system used these observations to formulate a hypothesis linking ethylene-dependent transcriptional activation to precursor availability and proposed molecular profiling, metabolic measurements, and genetic perturbation experiments to test this relationship. Additional applications examined drought-resilience improvement, the relationship between ABA signaling and cuticular wax biosynthesis, and gametophytic self-incompatibility (Supplementary Figure 6A-C). Across these examples, the syntheses separated reported findings from unresolved questions and proposed biological relationships, thereby establishing a structured basis for subsequent experimental investigation.

To relate biological interpretation to quantitative molecular evidence, we further implemented gene-centric multi-omics exploration. We used RPL29 (GDT2T_hap116g02562), which encodes a protein of the 60S ribosomal subunit, as a representative example. MalusSage retrieved differential-expression records from 20 experimental contrasts across nine projects, expression profiles spanning five tissues from 16 projects, and chromatin-associated evidence comprising 10 ChIP-seq and eight ATAC-seq peaks within 1 kb of the gene model (Figure 5D). The platform also aligned transcript abundance with volatile-metabolite profiles across three apple cultivars and six developmental stages. Functional annotations and the 18 highest-ranked metabolite associations supplied further context for examining the queried gene (Supplementary Figure 6D, E). The resulting gene-centric view brings together gene expression, regulatory observations, and metabolic associations within a single analytical framework.

The visualization module also supports datasets provided by users (Figure 5E). Using apple transcriptomic data, the platform generated a differential-expression heatmap comprising 25 genes across 18 experimental conditions, a volcano plot of 5,718 significant differentially expressed genes, and a weighted correlation network containing 20 nodes and 33 edges. Genes were subsequently ranked by weighted degree to summarize network connectivity and support exploratory candidate-gene prioritization. These applications illustrate how MalusSage combines evidence-grounded knowledge retrieval and research synthesis with quantitative multi-omics exploration in an integrated environment for apple functional genomics and breeding research.

## Discussion

Apple improvement increasingly requires integration of knowledge across genetics, gene regulation, physiology, fruit quality and environmental adaptation, yet the resources needed for such work remain dispersed across publications and heterogeneous genomic, transcriptomic, chromatin profiling and metabolomic datasets. The genomic heterozygosity and cultivar diversity of apple, together with multiple coexisting reference assemblies, complicate that integration, and differences in gene identifiers, experimental designs and measurement conventions hinder cross-study comparison (Sun et al., 2020; Li et al., 2025). General-purpose large language models offer an accessible interface to scientific information, but their limited knowledge of apple-specific nomenclature and experimental context reduces their reliability for specialized research; recent plant-focused language models and knowledge-based systems indicate the value of domain adaptation and structured knowledge integration (Yang et al., 2025; R. Zhang et al., 2025; Yu et al., 2026). A research-oriented system, however, requires more than a domain-adapted model: answers must be connected to high-quality biological resources with the provenance of supporting evidence retained.

MalusSage was developed to meet these requirements by combining domain-specific language modeling, curated biological resources and evidence-grounded retrieval within a single platform; standardizing gene identifiers against the GDT2T reference genome organized heterogeneous records into complementary training and evidence resources (Figure 1A). Continual pre-training improved domain language modeling, and supervised fine-tuning strengthened answer formulation, generation stability and expert-rated completeness and presentation (Figures 1E and 2C, F, H, I). Sequential adaptation reduced domain perplexity by 21.2%, yet its effect on expert-assessed factual accuracy was not statistically significant (Figures 1E and 2I), and numerical or parameter errors accounted for 74.4% of the 394 zero-scored SFT-811 responses (Figure 2G; Supplementary Figure 3E). Communicating scientific knowledge must therefore be distinguished from reliably retrieving experimental observations, and MalusSage combines domain adaptation with external evidence rather than relying on parametric knowledge alone.

A central component of MalusSage is its dual-track retrieval architecture, which links a structured multi-omics repository to a literature repository (Figure 3A). Structured records provide gene-expression measurements, regulatory relationships and gene-metabolite associations, whereas literature passages retain the experimental context and interpretations reported in individual studies (Figures 1B, C and 3A, B). Separate procedures retrieve numerical and relational information from indexed tables and contextual findings from the literature, and the results are combined into a shared evidence context with source identifiers retained during generation (Figures 3A, B). Because experimental values and molecular relationships depend on genotype, tissue, treatment, stage and comparison, external evidence reduces the need to reconstruct such context from parameters alone.

Retrieval augmentation increased accuracy by 29.4-47.7 percentage points across the four factual extraction tasks and improved the proportion of evidence-supported answer content from 69.33% to 86.93% (Figure 3C, D). External evidence thus not only facilitates recovery of specific experimental information but also strengthens the evidential basis of responses, and retained source identifiers let researchers inspect the context underlying individual statements (Figure 3A, B, E). The architecture also supports research-direction synthesis, for which evidence from multiple studies must be integrated rather than extracted from a single record; across four topics, SFT-811+RAG1 scored higher than standalone SFT-811 for evidence coverage, logical synthesis, research utility and completeness, although readability decreased modestly (Figure 4C, D). Retrieval therefore benefits both factual answering and the organization of broader knowledge, but the readability reduction indicates a continuing need to balance evidence density against clear communication.

Three limitations remain. First, reliable retrieval depends on the coverage and quality of the underlying resources: although MalusSage includes substantial transcriptomic, regulatory, metabolomic and literature resources, its records do not represent every cultivar, wild Malus relative, developmental condition or biological process equally (Figure 1A-C; Supplementary Tables 1-4), and differences among genome assemblies may cause incomplete entity matching. The absence of a record should therefore not be taken as evidence that a relationship does not exist. Future development should extend cultivar and wild-relative coverage, improve cross-assembly identifier mapping and expand non-English literature to reduce bias in evidence availability.

Second, errors in evidence-grounded generation have distinct causes and should not be grouped as a single category of hallucination (Ji et al., 2023). Parametric hallucination denotes unsupported or fabricated content generated from learned representations when no relevant evidence is available; retrieval insufficiency arises when required information is absent from the resources or is not retrieved; and evidence-interpretation errors occur when relevant records are retrieved but their experimental scope, biological meaning or statistical relationships are misinterpreted. A gene-metabolite association, for example, does not imply direct regulatory interaction, and evidence obtained under one condition cannot be generalized automatically to other tissues or stages. The retrieval and synthesis audits showed that evidence availability, relevance, source traceability and claim-level support are distinct properties (Figure 3D; Figure 4E; Supplementary Figure 5C, D): identifiable citations do not by themselves guarantee correct interpretation. Further development should strengthen numerical validation, source-to-claim alignment and context checking while distinguishing direct evidence from inference.

Third, the current evaluation covers selected tasks and topics rather than the full range of apple research. The framework included 130 expert-assessed questions, 420 items across four automated factual evaluation categories and 16 reviews spanning four topics (Figures 2A, H; 3C, D; 4B). Although these characterize complementary aspects of performance, they cannot capture the diversity of practical questions or establish that model-generated hypotheses will lead to successful experiments or improved breeding outcomes; the platform’s current applications do not constitute a comprehensive validation of autonomous research workflows (Figure 5A-E). Future evaluations should include broader topics, additional independent experts and prospective experimental validation, in which candidate genes and hypotheses are assessed against experimental outcomes rather than language quality alone.

At its current stage, MalusSage functions as an integrated research workspace for literature interpretation, molecular evidence retrieval and exploratory data analysis. Evidence-grounded question answering links mechanistic statements to supporting literature (Figure 5B); research-direction synthesis structures findings, unresolved questions, hypotheses and experimental strategies (Figure 5C); gene-centric multi-omics exploration examines differential and tissue expression, regulatory evidence and transcript-metabolite relationships in one interface, as illustrated by the RPL29 example (Figure 5D); and visualization of user-uploaded datasets supports differential-expression analysis and weighted expression networks (Figure 5E). These functions serve candidate-gene discovery, functional annotation, prioritization of molecular associations and hypothesis formulation, but the platform is intended to assist rather than replace experimental judgement: correlation networks, computational rankings and literature-derived hypotheses still require independent interpretation and experimental confirmation.

Future development can proceed at several levels. In the short term, priorities are resource quality and coverage, literature retrieval and citation verification, and numerical and claim-level validation, which address the limitations identified above; recent advances in conversational AI for plant phenotyping (Chen et al., 2026) and in the integration of omics, phenomics and enviromics (H. Li et al., 2026) indicate how such systems can be extended. In the medium term, additional modalities such as genomic variation, high-resolution images, spectral measurements and field phenotypes could move the platform toward genotype-phenotype analysis, and analytical agents could convert natural-language questions into constrained computational workflows whose inputs, parameters, outputs and evidence sources remain inspectable. Over the longer term, connections to breeding databases, germplasm resources and multi-environment phenotyping datasets could support systematic comparison of candidate genes and alleles across backgrounds and environments, which will require collaboration among computational researchers, geneticists, physiologists and breeders as well as prospective validation in independent populations.

The value of domain-specific biological AI should ultimately be assessed by its capacity to connect reliable knowledge with reproducible analysis and experimentally testable hypotheses rather than by model scale alone. Combining domain adaptation, standardized multi-omics resources and traceable evidence may provide a transferable framework for other perennial fruit crops, although extension to additional species would require species-specific resources and independent evaluation. By bringing together literature-derived mechanisms, multi-omics associations, candidate-gene prioritization and breeding-relevant phenotypes, evidence-grounded systems may help researchers identify promising alleles, investigate the genetic basis of agronomic traits and design focused validation strategies. MalusSage is an initial step toward this objective: an apple-domain research platform in which language models provide access to structured biological evidence and analytical tools, while scientific conclusions remain traceable, testable and grounded in experimental research.

## Experimental procedures

### Data collection and quality control

Public apple (*Malus domestica*) multi-omics datasets and scientific literature were collected, prioritizing diverse cultivars, tissues, developmental stages and experimental conditions while minimizing redundant designs. Genomic coordinates and gene identifiers were standardized against GDT2T (Su et al., 2024), yielding 44,375 reference gene identifiers. NCBI Sequence Read Archive (SRA) files were checked for integrity, MD5 consistency, archive validity and paired-end correspondence. Metadata from BioSample, GEO and associated studies were harmonized. Multi-omics processing was organized using Snakemake (Mölder et al., 2021).

The datasets comprised 396 RNA-seq runs from 20 projects (363 runs from 16 projects for differential-expression analysis), 79 chromatin-profiling runs from five projects, and 498 metabolite measurement records from two studies (Liu et al., 2021; Vittani et al., 2023; Supplementary Tables 1-4). English and Chinese publications were retrieved from Web of Science and CNKI, respectively. Together with specialized textbooks and reference documents, the screened collection comprised 37,608 publications and textbooks.

### Transcriptomic profiling and differential-expression analysis

RNA-seq reads were filtered using fastp (v1.3.6; Chen et al., 2018) and aligned to GDT2T using STAR (v2.7.10b; Dobin et al., 2013) in two-pass mode. Gene-level read counts were derived from the alignments, and expression was quantified as fragments per kilobase of transcript per million mapped fragments (FPKM), using gene spans for length normalization. Agreement with alternative exon-union estimates was assessed separately. Gene annotations were processed with GffRead (Pertea and Pertea, 2020). Differential expression was assessed independently for each contrast using PyDESeq2 (v0.5.4; Muzellec et al., 2023), with adjusted *P* < 0.05 and |log_2_fold change| ≥ 1. Of 111 contrasts, 110 yielded differentially expressed genes, producing 539,447 structured statements containing gene identifiers, projects, contrasts, fold changes, adjusted *P* values and expression directions.

### Chromatin profiling and regulatory evidence integration

ChIP-seq, ATAC-seq and DAP-seq reads were aligned to GDT2T haplotype 1 using Bowtie2 (v2.4.1; Langmead and Salzberg, 2012) and processed with samtools (v1.9; Li et al., 2009). ATAC-seq alignments were filtered at mapping quality ≥ 10. Narrow peaks were called using MACS3 (v3.0.4; Zhang et al., 2008; *q* < 0.05), without input-control libraries as background. Peaks were assigned to the nearest gene spans using bedtools closest (v2.31.1; Quinlan and Hall, 2010), retaining equidistant genes. Distances were calculated independently of gene orientation. Overlapping intervals were assigned zero distance, and associations within 1 kb were flagged. Eight runs without peaks, five input controls and six failed runs were excluded. Deduplication by run, peak coordinates and gene identifier yielded 928,873 peak-to-gene records from 60 runs (53 ChIP-seq, six ATAC-seq and one DAP-seq), comprising 526,609 ChIP-seq, 401,867 ATAC-seq and 397 DAP-seq records. Detailed parameters are provided in the Supplementary Information.

### Metabolomic profiling and cross-omics integration

Curated metabolomic measurements comprised 311 volatile, 97 polyphenol and 90 lipid records. Cultivars, developmental stages and postharvest treatments were harmonized with corresponding transcriptomic datasets. Spearman rank correlation yielded 4,274 gene-metabolite associations, stored with gene identifiers, metabolite annotations, correlation coefficients and associated statistical values.

### Construction of domain-specific training corpora

The continual pre-training (CPT) corpus comprised 556,410 documents from existing domain resources, structured multi-omics records, scientific literature and textbooks. Publications were converted to machine-readable text using MinerU (v3.4.4; B. Wang et al., 2024), and multi-omics records were verbalized while preserving biological and quantitative information (S. Wang et al., 2025). Documents were categorized by subject without category balancing and randomly divided at the document level into 528,591 training and 27,819 initial validation documents.

For supervised fine-tuning (SFT; Yang et al., 2025; Z. Wang et al., 2025), candidate question-answer pairs were generated, quality-filtered, pooled, stratified and verified, yielding 250,000 instruction-response pairs covering factual knowledge, mechanisms, experimental interpretation, comparative analysis and research reasoning. Four response-length strata (short, medium, long and extra-long) were used.

### Domain adaptation of the foundation model

Qwen3.8-27B (Qwen Team, 2026) was sequentially adapted through CPT and SFT using low-rank adaptation (LoRA; Hu et al., 2022), with backbone weights frozen at each stage. CPT checkpoints were evaluated on domain-specific and general-language validation data. The selected CPT-500 adapter was integrated with the foundation model before instruction tuning on the SFT dataset. SFT-811 was selected for subsequent evaluations.

### Model evaluation framework

Base, CPT-500 and SFT-811 were evaluated under identical closed-book conditions without retrieval augmentation (Yang et al., 2025; Yu et al., 2026). Domain perplexity (PPL) was calculated as the exponential of evaluation loss on 22,845 validation documents after removing 4,974 training-overlapping entries. Domain question answering was evaluated on 845 questions across 14 categories using greedy decoding (maximum 1,024 new tokens; thinking mode disabled). Metrics included character-level ROUGE-L (Lin, 2004), character-level 4-gram recall, equal-length F1 (4-gram F1 after truncation to reference length) and an LLM-judge score (Zheng et al., 2023).

General-language PPL was assessed on 2,000 English WikiText-2 and 2,000 Chinese CLUE texts. Five-shot accuracy was evaluated on 13,957 unique MMLU test questions (Hendrycks et al., 2021) and 1,346 C-Eval validation questions (Huang et al., 2023), selecting options by maximum mean continuation log-likelihood. Language drift, repetition, length-limit termination and zero-score error categories were also examined.

AppleQA comprised 130 literature-derived questions with reference answers across 14 research areas and five task categories: concept definition, mechanistic explanation, data interpretation, experimental design and comparative reasoning. Three domain experts independently scored anonymized responses for factual accuracy, completeness, reasoning and presentation (0-3 each). Overall scores were equally weighted dimension means; preferred responses and ties were recorded. Expert ratings were averaged per question and dimension. SFT-811 and Base were compared using two-sided paired Wilcoxon signed-rank tests, with unadjusted *P* values for four prespecified comparisons. Question-level nonparametric bootstrap resampling provided 95% confidence intervals.

### Dual-track retrieval-augmented generation

The dual-track retrieval-augmented generation framework (RAG1; Faridi et al., 2026) integrated two read-only repositories: structured multi-omics records and 552,857 literature passages from 37,608 publications and textbooks. Structured records were indexed by biological entities and experimental attributes, with integrity checks on counts, primary keys and biological and numerical fields. Literature records retained titles, publication years, available DOI identifiers and stable document and passage identifiers. The CPT corpus and retrieval repository were processed separately and measured at document and passage levels, respectively.

Questions underwent entity recognition and normalization using frozen dictionaries (Peng et al., 2022), generating original, normalized and English terminology queries, followed by structured, literature or hybrid routing. Retrieval was performed in parallel. Structured retrieval used gene-project-contrast SQL queries and frozen relation constraints (version 2). Literature retrieval combined FTS5 sparse retrieval (top 30; entity group AND keyword group) and dense retrieval (top 50 per query; 384-dimensional MiniLM embeddings; Zhao et al., 2024). English terminology was used for dense retrieval of Chinese questions. Reciprocal rank fusion (*k* = 60; Bruch et al., 2024) retained 50 unique candidates, followed by document-level apple-anchor filtering and bge-reranker-v2-m3 reranking (J. Wang et al., 2024). Up to three passages from each ranking were interleaved and deduplicated to preserve candidates from the initial ranking. Composite questions were retrieved by facet.

Structured routes received up to three records, and hybrid routes up to three structured and three literature records. Evidence admission used development-set-frozen thresholds (direct: 0.836955; background: 0.805785; within-question rank ≤ 1). Admitted evidence was assigned [S] or [D] identifiers. Generation was evidence-constrained, required inline citations and explicitly reported insufficient evidence. Retrieval, admission and generation were logged separately.

### Evaluation of retrieval-augmented question answering

SFT-811 and SFT-811+RAG1 were compared on general apple-domain question answering, study-characteristic extraction, assay-record extraction and metabolite-association extraction (Khraisha et al., 2024). Reference answers were derived from scientific records and curated evidence. Each task was independently repeated three times under identical evaluation criteria, and mean accuracy was reported.

Answer support was assessed on 40 questions sampled proportionally across 14 research themes from 119 evidence-bearing questions (minimum two per stratum). Three experts independently scored individual claims (0-3) in randomized, anonymized paired responses against identical question-specific evidence. Supported-claim proportions were calculated per response and averaged across experts and questions. Retrieval was audited on 130 questions for evidence coverage, evidence relevance and citation traceability (Gao et al., 2023; Xiong et al., 2024). Coverage measured the proportion of questions with retrieved evidence across all 130 questions; relevance and traceability measured whether evidence addressed the question and whether its sources were identifiable, respectively, among the 119 evidence-bearing questions.

### Evaluation of research-direction synthesis

Base-27B, CPT-500, SFT-811 and SFT-811+RAG1 each generated reviews on cuticular wax and drought response, gametophytic self-incompatibility, fruit expansion and ripening, and anthocyanin biosynthesis. Retrieval-augmented synthesis decomposed topics into subquestions and incorporated literature evidence with statement-level citations (Gao et al., 2023). Three experts independently evaluated anonymized reviews for evidence coverage, logical synthesis, research utility, completeness and readability (0-3; Fabbri et al., 2021), with overall preference rated separately (1-5). Scores were averaged across experts and topics and summarized descriptively. A representative synthesis was audited for bibliographic verification (title, year and DOI where available) and claim-level citation quality, classifying selected statements as directly supported, indirectly supported or incorrectly attributed (Gao et al., 2023; Gravel et al., 2023).

### Web-based research platform implementation

MalusSage integrated question answering, research-direction synthesis and multi-omics visualization through a web interface connected to the model service via an authenticated API gateway. Question answering displayed source-linked responses (Gao et al., 2023; S. Wang et al., 2025; Yu et al., 2026), while research synthesis organized evidence into established findings, knowledge gaps, hypotheses and experimental strategies. The visualization module supported gene-centric exploration and user-supplied datasets, including differential-expression visualization, transcript-metabolite alignment, correlation networks and connectivity-based gene ranking. Outputs were generated from supplied data and analytical settings.

## Author contributions

Y.X., Q.G. and Y.Z. conceived, designed and supervised the project. Z.L., X.W., C.L., X.S., Y.B., M.L., W.Z., X.D., E.Q., X.Z., and J.W. collected, processed, and curated the literature and multi-omics datasets. Z.L. and X.W. constructed the training corpora, performed model training and optimization, and developed the retrieval-augmented generation framework and web platform. Z.L., X.W., X.C., J.H., C.N., and X.L. conducted model evaluation, data analysis, and visualization. Z.L., Y.X., Q.G. and Y.Z. wrote and revised the manuscript. All authors reviewed and approved the final manuscript.

## Acknowledgements

This study was supported by the Fundamental and Interdisciplinary Disciplines Breakthrough Plan of the Ministry of Education of China (JYB2025XDXM706), the Shaanxi Provincial Special Program for Talent Recruitment and Shared Employment through University-Industry Collaboration (TG20250966), the Key Research and Development Program of the Xinjiang Uygur Autonomous Region (2025B04018), and the National Natural Science Foundation of China (32371694).

## Data and code availability

The publicly available sequencing and metabolomic datasets used in this study are listed in Supplementary Tables 1-4, together with their corresponding accession numbers or original sources. The processed multi-omics datasets, evaluation benchmarks, and associated results are provided in the Supplementary Information and Supplementary Data. Details of training corpus construction, model architecture, training configurations, retrieval procedures, evaluation protocols, and statistical analyses are described in the Methods and Supplementary Information to facilitate reproducibility.

MalusSage 1.0 is accessible through an interactive web portal at https://www.malussage.cn/, providing domain-specific question answering, evidence-grounded research-direction synthesis, and multi-omics exploration. MalusSage will continue to evolve through versioned updates to its domain-specific model, biological knowledge resources, and analytical capabilities.

## Supporting information

Additional supporting information may be found online in the Supporting Information section at the end of the article.

**Supplementary Figure 1.** Composition and characteristics of the apple multi-omics resources.

**Supplementary Figure 2.** Assessment of gene-length conventions for transcriptomic expression normalization.

**Supplementary Figure 3.** Training corpus composition, training dynamics, and residual answer errors.

**Supplementary Figure 4.** Representative examples of dual-track evidence retrieval in MalusSage.

**Supplementary Figure 5.** Extended evaluation and citation verification of research synthesis.

**Supplementary Figure 6.** Additional web-based research applications and multi-omics exploration.

**Supplementary Table 1.** RNA-seq datasets and unique mapping rates used in this study.

**Supplementary Table 2.** Summary of projects and analytical data layers used in this study.

**Supplementary Table 3.** Epigenomic sequencing and peak annotation datasets used in this study.

**Supplementary Table 4.** Compound-profile samples and paired RNA-seq availability used in this study.

**Supplementary Table 5.** Summary of RNA-seq differential expression analyses by project.

**Supplementary Table 6.** Distribution of training and validation data across subject categories.

**Supplementary Table 7.** Distribution of instruction-tuning examples by subject category and length.

**Supplementary Table 8.** Training configurations for continued pretraining and supervised fine-tuning.

**Supplementary Table 9.** Evaluation questions used for the Apple Question Answering benchmark.

