## Supplementary Figures for "MalusSage 1.0: a large language model for evidence-grounded apple research"

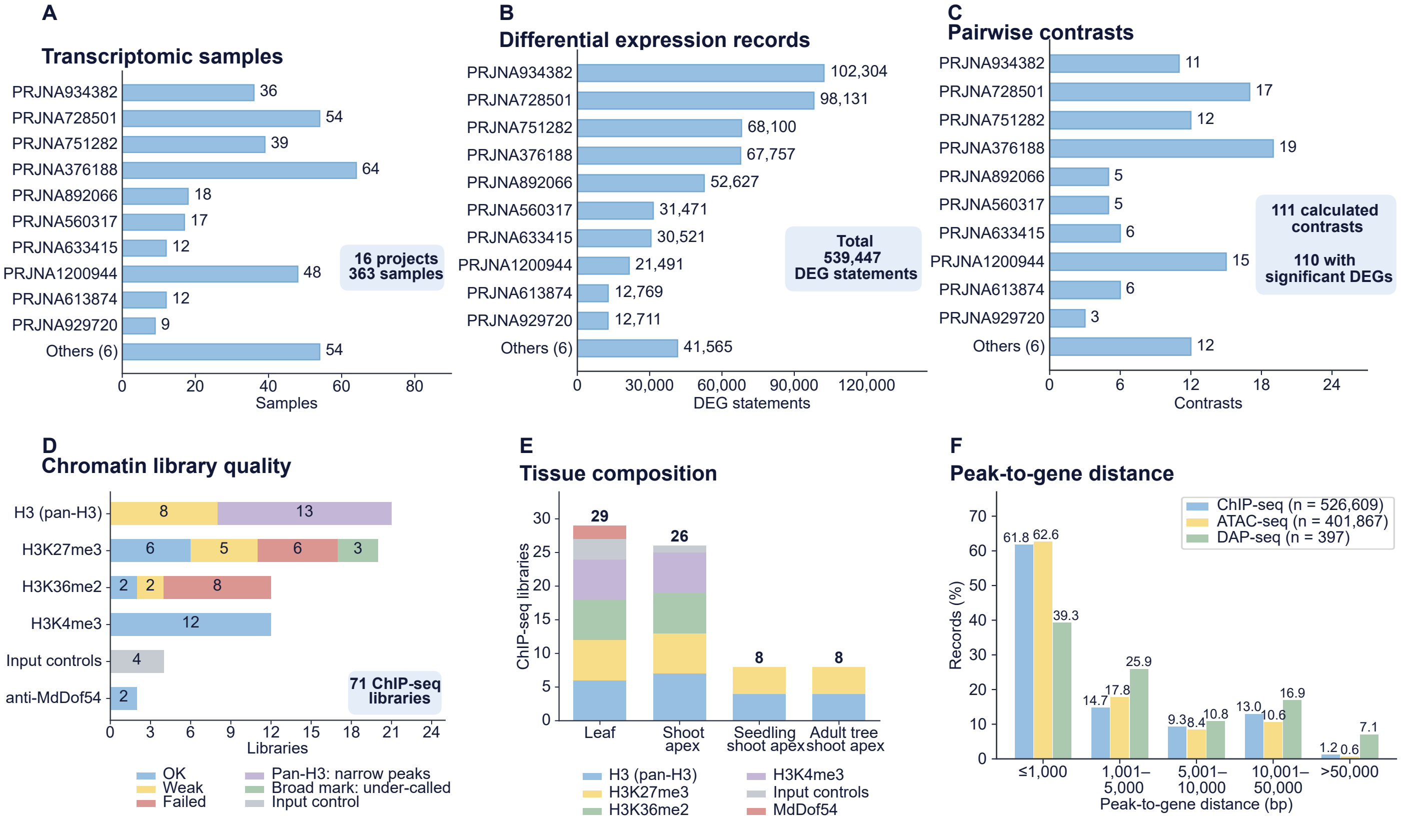


**Supplementary Figure 1. Composition and characteristics of the apple multi-omics resources.** (A) Distribution of 363 RNA-seq samples across 16 projects. (B) Number of differential-expression statements across projects. (C) Distribution of pairwise experimental contrasts. (D) Quality assessment of 71 ChIP-seq libraries. (E) Tissue composition of the ChIP-seq libraries. (F) Distribution of peak-to-gene distances among ChIP-seq, ATAC-seq, and DAP-seq records.

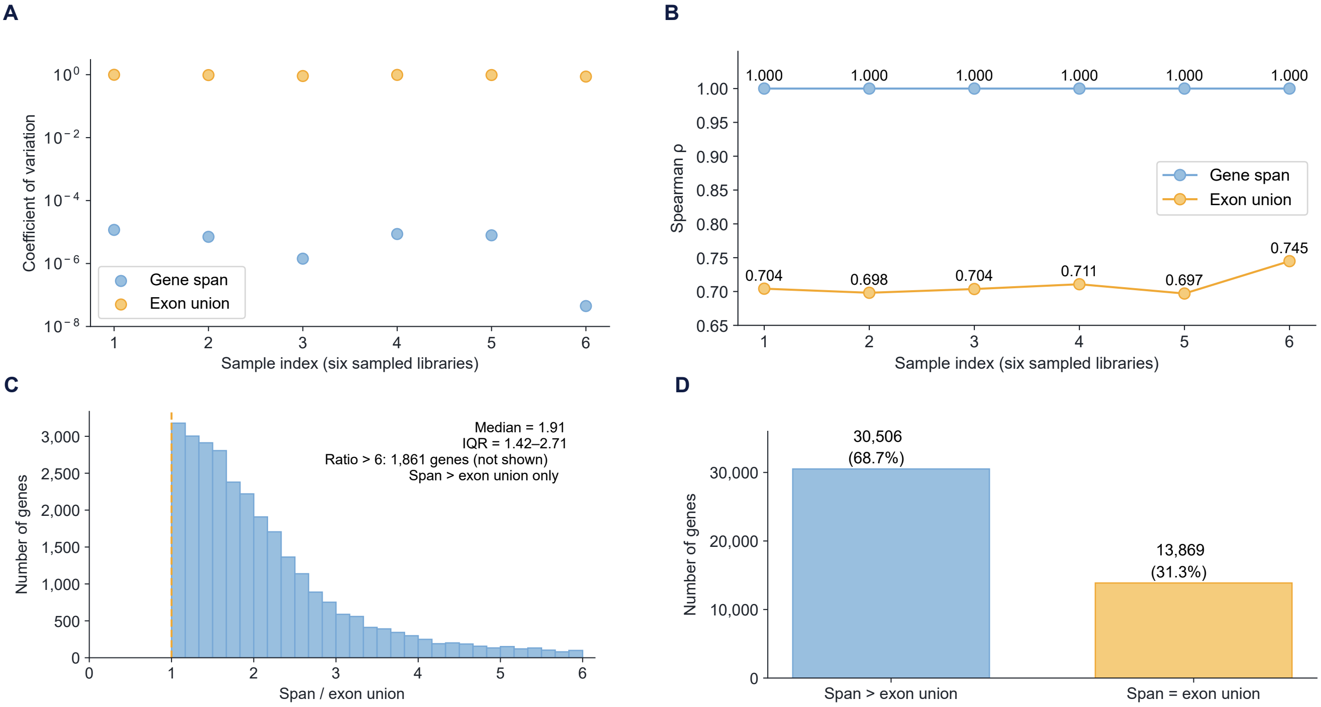


**Supplementary Figure 2. Assessment of gene-length conventions for transcriptomic expression normalization.** (A) Coefficients of variation calculated using gene span and exon union across six representative RNA-seq libraries. (B) Spearman correlations obtained using the two gene-length conventions. (C) Distribution of gene span-to-exon union length ratios among genes whose lengths differed between the two conventions. (D) Numbers and proportions of genes with identical or differing lengths under the two conventions.

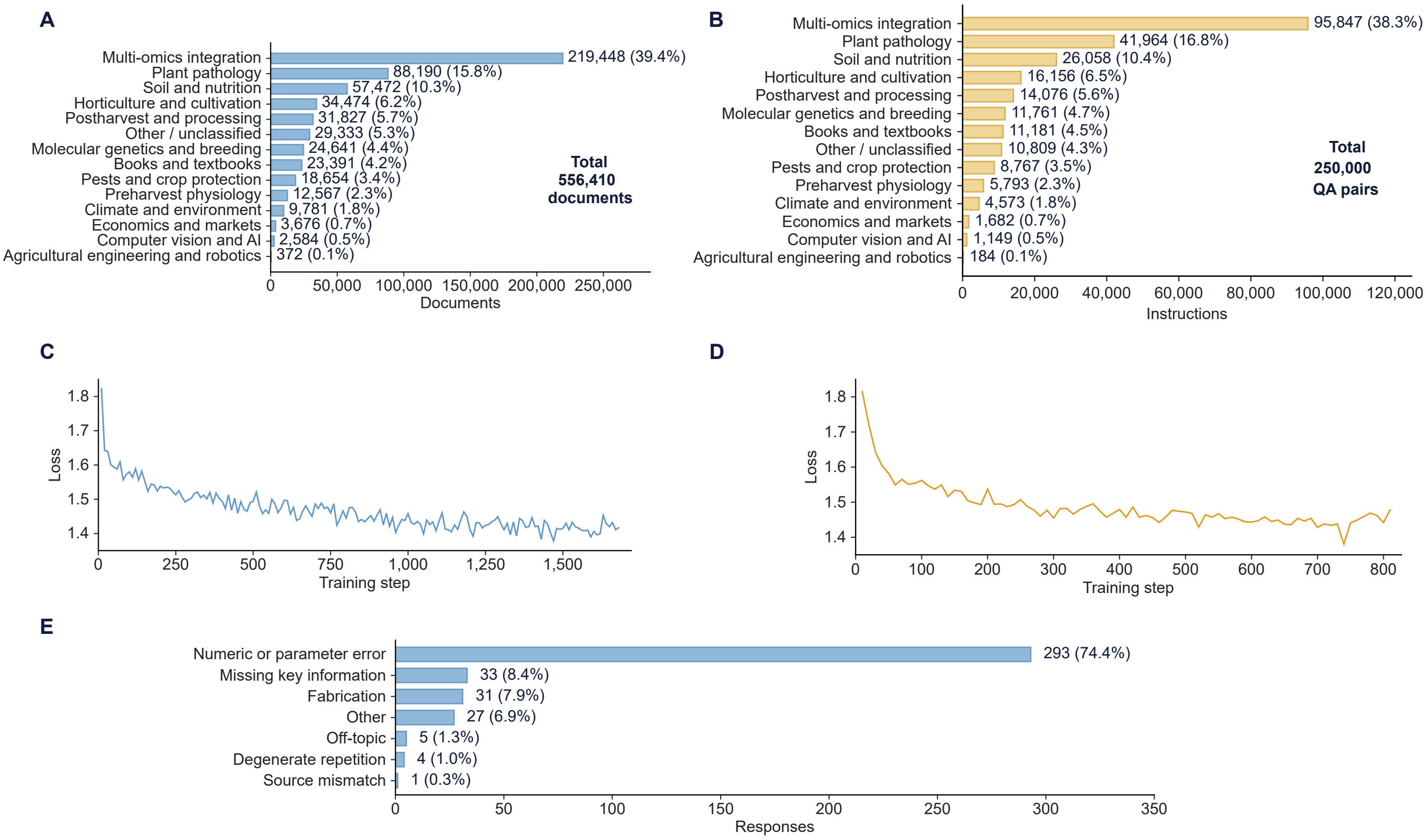



**Supplementary Figure 3. Training corpus composition, training dynamics, and residual answer errors.** (A, B) Topic distributions of the continual pre-training (CPT) corpus and supervised fine-tuning (SFT) dataset, respectively. (C, D) Training loss curves during CPT and SFT, respectively. (E) Distribution of error categories among 394 responses generated by SFT-811 that received a score of zero in the diagnostic evaluation.

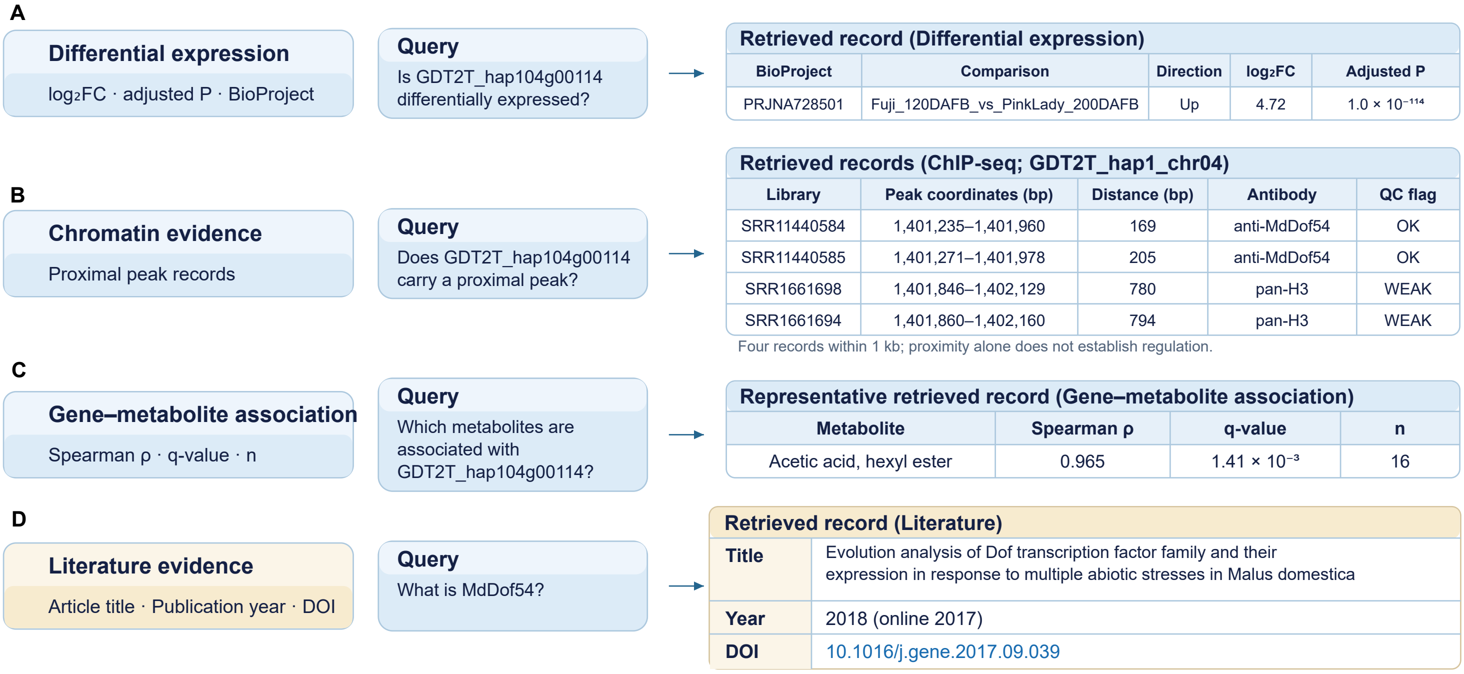



**Retrieved record (Differential expression)**

| BioProject | Comparison | Direction | $log_2FC$ | Adjusted P |
| --- | --- | --- | --- | --- |
| PRJNA728501 | Fuji_120DAFB_vs_PinkLady_200DAFB | Up | 4.72 | $1.0 \times 10^{-114}$ |



**Retrieved records (ChIP-seq; GDT2T_hap1_chr04)**

| Library | Peak coordinates (bp) | Distance (bp) | Antibody | QC flag |
| --- | --- | --- | --- | --- |
| SRR11440584 | 1,401,235–1,401,960 | 169 | anti-MdDof54 | OK |
| SRR11440585 | 1,401,271–1,401,978 | 205 | anti-MdDof54 | OK |
| SRR1661698 | 1,401,846–1,402,129 | 780 | pan-H3 | WEAK |
| SRR1661694 | 1,401,860–1,402,160 | 794 | pan-H3 | WEAK |

Four records within 1 kb; proximity alone does not establish regulation.



**Representative retrieved record (Gene–metabolite association)**

| Metabolite | Spearman $\rho$ | q-value | n |
| --- | --- | --- | --- |
| Acetic acid, hexyl ester | 0.965 | $1.41 \times 10^{-3}$ | 16 |



**Retrieved record (Literature)**

| | |
| --- | --- |
| **Title** | Evolution analysis of Dof transcription factor family and their expression in response to multiple abiotic stresses in Malus domestica |
| **Year** | 2018 (online 2017) |
| **DOI** | 10.1016/j.gene.2017.09.039 |

**Supplementary Figure 4. Representative examples of dual-track evidence retrieval in MalusSage.** (A) Retrieval of differential-expression records. (B) Retrieval of proximal chromatin-peak records. (C) Retrieval of gene-metabolite associations. (D) Retrieval of literature evidence with identifiable bibliographic information. Neither chromatin-peak proximity nor gene-metabolite correlation establishes a causal regulatory relationship.

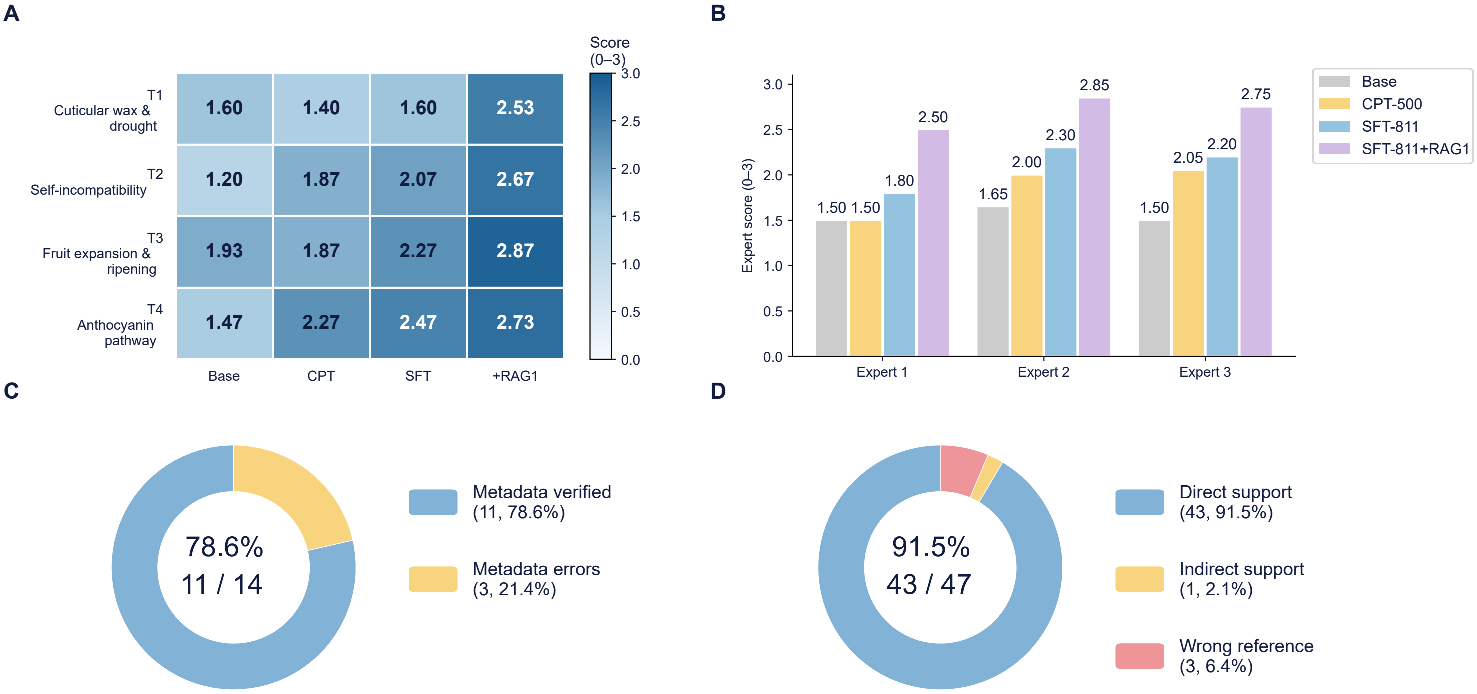



**Supplementary Figure 5. Extended evaluation and citation verification of research synthesis.** (A) Mean expert scores across four research directions and four model configurations. (B) Mean scores assigned by individual experts to each model configuration. (C) Verification of reference metadata. (D) Claim-level assessment of evidential support. Panels C and D present the citation audit of a representative retrieval-augmented review rather than aggregate results across all reviews.

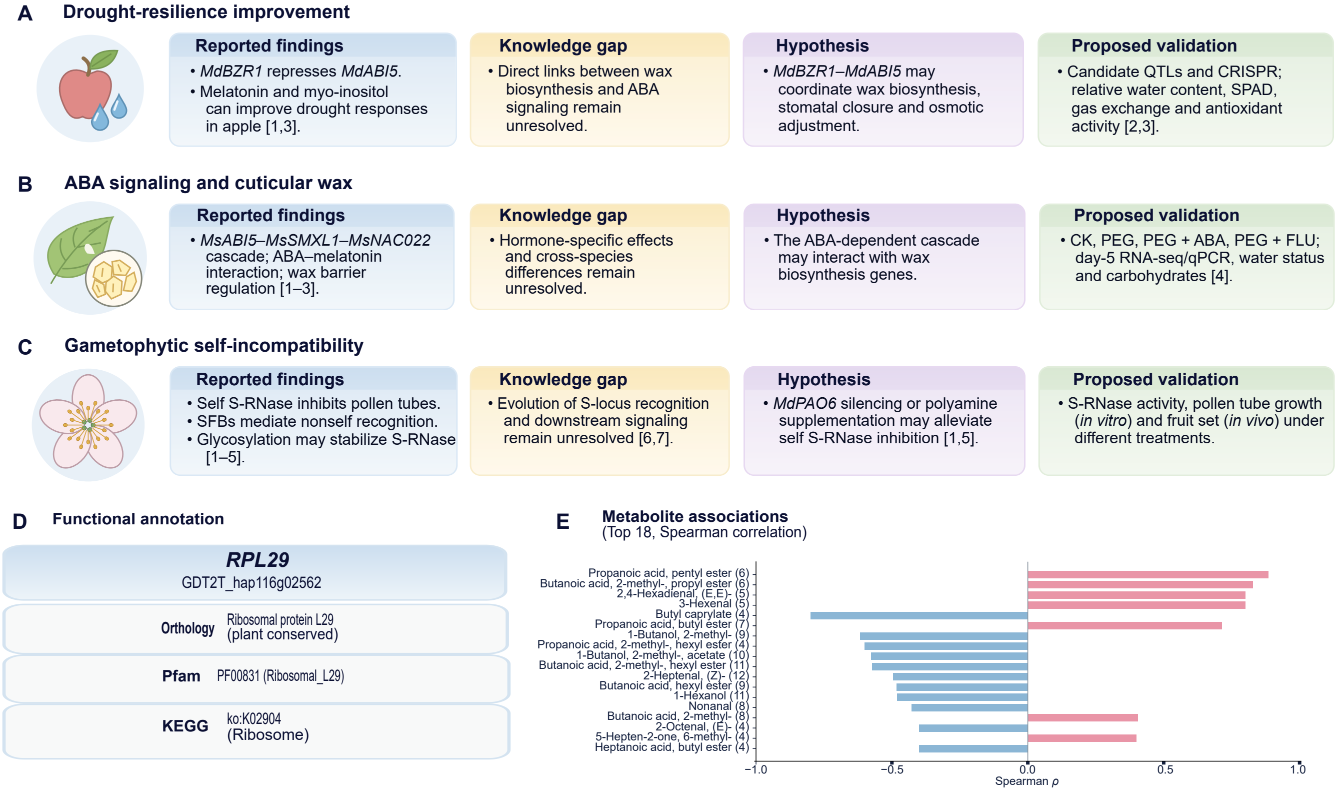



**Supplementary Figure 6. Additional web-based research applications and multi-omics exploration.** (A-C) Representative research-direction syntheses concerning drought-resilience improvement, ABA signaling and cuticular wax biosynthesis, and gametophytic self-incompatibility, respectively. Each synthesis presents reported findings, knowledge gaps, hypotheses, and proposed validation strategies. (D) Functional annotation of RPL29 (GDT2T_hap116g02562). (E) The top 18 retrieved gene-metabolite associations for RPL29, expressed as Spearman correlation coefficients. The proposed hypotheses and molecular associations require further experimental validation.
